# In Vitro Activity of N4-Hydroxycytidine Conjugates Against Multiple Influenza Strains and Protective Efficacy of SN_9 in Mice

**DOI:** 10.64898/2026.12.27.776943

**Authors:** Andrei E. Siniavin, Natal’ya S. Shastina, Elizaveta S. Darnotuk, Sergey I. Luyksaar, Anna M. Inshakova, Nailya A. Zigangirova, Vladimir A. Gushchin

## Abstract

Influenza A viruses remain an important cause of seasonal respiratory disease and a continuing zoonotic and pandemic threat. Although neuraminidase inhibitors and polymerase inhibitors are available, their clinical benefit is influenced by the timing of treatment, viral susceptibility and the emergence of resistance. These limitations support the development of antiviral agents that act through mechanisms distinct from those of currently used drugs and retain activity across genetically and antigenically diverse influenza viruses. N4-Hydroxycytidine (NHC) is a ribonucleoside analogue that is converted intracellularly to its triphosphate form and incorporated by viral RNA-dependent RNA polymerase, increasing transition mutagenesis and reducing the production of infectious viral progeny. Here, we investigated the in vitro activity of NHC and a panel of NHC ester conjugates against nine influenza A virus strains representing H1N1, H1N1pdm09, H2N2, H3N2, H5N1 and H7N9 subtypes. Antiviral activity was quantified in MDCK_Ln cells using inhibition of virus-induced cytopathic effect and an MTT assay. NHC displayed broad activity, with IC_50_ values of 0.7–4.0 μM. Several ester conjugates, particularly SN_5, SN_6, SN_10, SN_11, SN_12 and SN_22, retained low-micromolar activity across the panel. SN_9, the 5′-O-(3-phenylpropionyl) derivative of NHC, inhibited all tested strains, with IC_50_ values of 4.5–15.0 μM. In this assay, EIDD-2801 (molnupiravir) showed substantially higher IC_50_ values than NHC and the most NHC conjugates. We next evaluated SN_9 in BALB/c mice challenged intranasally with A/PR/8/34 (H1N1) or A/Aichi/2/68 (H3N2). Treatment was initiated one hour before infection and continued twice daily for five days. SN_9 treatment was associated with improved survival relative to vehicle-treated animals in both models. Together, these findings identify NHC ester conjugates as a broad-spectrum anti-influenza candidates and demonstrate *in vivo* protective activity of SN_9 in two mouse challenge models.

## Introduction

Influenza A viruses (IAVs) continue to cause substantial morbidity and mortality worldwide. Their segmented RNA genome, broad host range and capacity for antigenic drift and reassortment enable the continuous emergence of antigenically distinct seasonal viruses and occasional zoonotic strains with pandemic potential. The diversity of circulating subtypes, including human H1N1 and H3N2 viruses and avian-origin H5 and H7 viruses, creates a continuing need for antiviral agents with activity across a broad range of influenza A viruses [1,2].

Current influenza antivirals target distinct steps of the viral life cycle. Neuraminidase inhibitors such as oseltamivir inhibit the release of newly formed virions and remain an established option for treatment, particularly when administered early. However, clinical effectiveness is time-dependent, and reduced susceptibility can arise through changes in neuraminidase. Polymerase inhibitors provide an alternative approach, but the availability of drugs with distinct mechanisms and broad activity remains limited. A compound acting directly through viral RNA synthesis and mutagenesis may complement existing therapies and may be particularly useful against viruses with reduced susceptibility to neuraminidase inhibitors [1,3].

N4-Hydroxycytidine (NHC; EIDD-1931) is a cytidine analogue with activity against a broad range of RNA viruses, including influenza A and B viruses. Following cellular uptake, NHC is phosphorylated to its active 5′-triphosphate metabolite. The triphosphate is accepted by viral RNA-dependent RNA polymerase (RdRp) and incorporated into viral RNA. Due to the tautomeric properties of the N4-hydroxy group, NHC can pair with either guanosine or adenosine, promoting transition mutations during subsequent rounds of RNA synthesis. In influenza models, NHC has been shown to reduce viral replication and disease in animals, with viral RNA sequencing and polymerase studies supporting a mutagenic mode of action [4].

Molnupiravir (EIDD-2801; MK-4482) is an orally bioavailable 5′-O-isobutyryl prodrug of NHC. The ester promoiety was designed to improve delivery of the polar parent nucleoside, followed by enzymatic conversion to NHC and intracellular phosphorylation. The prodrug concept is attractive because it can modify absorption, tissue distribution and metabolic stability. At the same time, the antiviral activity of a nucleoside prodrug depends on multiple sequential processes - stability in the formulation and biological fluids, membrane transport, enzymatic cleavage, nucleoside phosphorylation and accumulation of the active triphosphate in infected tissues. These steps may differ between cell lines and animal species, so the apparent *in vitro* activity of an intact prodrug does not necessarily predict its *in vivo* efficacy [5,6].

Recent work has extended the chemical space of NHC prodrugs beyond molnupiravir. NHC derivatives bearing 5′-O-ester substituents based on aromatic carboxylic acids have been synthesized and evaluated against coronaviruses, revealing that relatively small changes in the acyl residue can substantially alter antiviral activity [5]. In that series, the 3-methylphenoxyacetate conjugate SN_22 showed particularly strong activity, whereas a phenylcyclopropanecarboxylate derivative was markedly less active, a result attributed to reduced susceptibility to enzymatic hydrolysis. Other NHC analogues, including N4-O-acyl derivatives, have also demonstrated activity against influenza A and B viruses, supporting the broader feasibility of modifying the NHC scaffold while retaining the antiviral pharmacophore [7].

SN_9 is the 5′-O-(3-phenylpropionyl) ester of NHC. Its structure combines the NHC nucleoside pharmacophore with a phenylpropionyl promoiety linked through the 5′-oxygen of ribose. Previous work from our group described the synthesis and antiviral properties of SN_9 and related NHC conjugates, including activity in respiratory virus models [6,8]. The influenza activity of a wider panel of NHC conjugates, however, has not been systematically compared across multiple influenza A subtypes in a single cell-based assay.

In the present study we compared NHC and a panel of NHC ester conjugates with EIDD-2801 against nine influenza A strains representing multiple subtypes and epidemiological backgrounds. Second, we assessed the protective efficacy of SN_9 in BALB/c mice challenged with A/PR/8/34 (H1N1) or A/Aichi/2/68 (H3N2), using oseltamivir and EIDD-2801 as reference treatments. By combining a broad in vitro strain panel with two in vivo challenge models, this study provides an integrated assessment of the anti-influenza potential of NHC ester conjugates.

## Materials and Methods

### Test compounds

NHC and the NHC conjugates SN_5, SN_6, SN_9, SN_10, SN_11, SN_12, SN_13, SN_16, SN_17, SN_22 and SN_23 were included in the in vitro experiments. SN_9 was synthesized in-house. Its chemical identity is 5′-O-(3-phenylpropionyl)-N4-hydroxycytidine. The synthesis of SN_9 was performed according to the previously reported procedure for this compound [8]. Briefly, the ribose 2′,3′-diol functions of NHC were protected, the 5′-hydroxyl group was selectively esterified with 3-phenylpropionic acid, and the protecting groups were subsequently removed to yield SN_9. The synthesis and analytical characterization of the broader family of NHC ester prodrugs have been reported previously [5,6].

Oseltamivir capsules were obtained from Ozon Pharmaceutics (Russia). Molnupiravir (EIDD-2801; Esperavir) was obtained from Sigma (USA). The compounds were prepared as stock solutions and diluted in cell-culture medium immediately before use.

### Influenza viruses and propagation in embryonated chicken eggs

Influenza virus strains were obtained from the State Collection of Viruses. The in vitro panel comprised A/Thailand/8/22 (H3N2), A/California/04/09 (H1N1pdm09), A/chicken/Moscow/2/07 (H5N1), A/Singapore/1/57 (H2N2), A/Darwin/9/21 (H3N2), A/PR/8/34 (H1N1), A/Victoria/2570/09 (H1N1pdm09), A/Anhui/1/2013 (H7N9) and A/Moscow/AS22/2026 (H3N2). A/PR/8/34 (H1N1) and A/Aichi/2/68 (H3N2) were used in the mouse experiments.

Virus stocks were propagated in the allantoic cavity of embryonated chicken eggs using established influenza virus isolation and propagation procedures [1,9]. Briefly, the allantoic cavity of embryonated eggs was inoculated with the respective virus suspension under aseptic conditions. Following incubation, the eggs were chilled to facilitate separation of the allantoic fluid from the membranes and embryo. Allantoic fluid was harvested, clarified to remove particulate material and aliquoted for storage until use

### Virus titration

Infectious virus titres were determined by endpoint dilution on MDCK_Ln cells. Serial tenfold dilutions of virus-containing liquid were inoculated onto cell monolayers, and infection was scored by the appearance of virus-induced cytopathic effect (CPE). The 50% tissue culture infectious dose (TCID50) was calculated using the method of Reed and Muench [10].

### In vitro antiviral activity assay

MDCK_Ln cells were seeded into 96-well tissue-culture plates and incubated overnight. On the following day, serial dilutions of the test compounds were added to the wells, after which cells were infected with the corresponding influenza virus strain at 100 TCID50 per well. Following a 1-h adsorption period, the inoculum was removed and the cells were overlaid with minimum essential medium (MEM) supplemented with 0.3% bovine serum albumin (BSA) and 1.2 μg/mL TPCK-treated trypsin, containing the corresponding compound dilutions. The plates were incubated for 72 h.

Virus-induced CPE was quantified using the MTT colorimetric assay, based on the conversion of the tetrazolium salt MTT to formazan by metabolically active cells [11,12]. Cell viability in infected compound-treated wells was normalized to infected untreated controls and uninfected cell controls, and the percentage of CPE inhibition was calculated. Concentration–response curves were fitted by nonlinear regression, and IC50 values with 95% confidence intervals were estimated.

### Animals and influenza challenge

Six-week-old female BALB/c mice were obtained from Cyagen (China). Animals were randomly allocated to experimental groups, with eight mice per group (n = 8). Mice were challenged intranasally with influenza virus at 3 median lethal doses (3 MLD50). Treatment (oral gavage) was initiated 1 h before infection and continued twice daily for five consecutive days. The daily doses were oseltamivir, 20 mg/kg/day; EIDD-2801, 500 mg/kg/day; and SN_9, 300 mg/kg/day in the A/PR/8/34 (H1N1) model. In the A/Aichi/2/68 (H3N2) model, SN_9 was evaluated at 300 and 500 mg/kg/day, alongside oseltamivir (20 mg/kg/day) and EIDD-2801 (500 mg/kg/day). This study was approved by the Biomedical Ethics Committee of the Gamaleya Center (protocol #48 dated June 16, 2023).

Body weight and survival were monitored daily following infection. Body weight was expressed as a percentage of the body weight measured before infection. Animals reaching the predefined humane endpoint were euthanized in accordance with the approved animal protocol.

### Statistical analysis

IC50 values were estimated by nonlinear regression and are reported with 95% confidence intervals. Body weight was expressed as a percentage of baseline body weight and plotted over time. Survival was analyzed using the Kaplan–Meier method.

## Results

### Broad in vitro activity of NHC and its ester conjugates against influenza A viruses

NHC and multiple NHC ester conjugates inhibited influenza virus-induced CPE across the nine-strain panel, although the magnitude of inhibition varied by compound and viral strain (Figure 1; Table 1). NHC showed the highest overall potency, with IC50 values ranging from 0.7 to 4.0 μM. This broad activity was observed across human seasonal strains, pandemic H1N1 strains and avian-origin H5N1 and H7N9 viruses.

**Table 1.** IC50 values of NHC and NHC conjugates against influenza A viruses. Values are IC50 in μM; 95% confidence intervals are shown in parentheses where provided. Values are reproduced from the supplied analysis file.

| **Compound** | **A/Thailand/8/22** | **A/California/04/09** | **A/chicken/Moscow/2/07** | **A/Singapore/1/57** | **A/Darwin/9/21** |
|---|---|---|---|---|---|
| NHC | 1.5 (0.9–2.0) | 2.2 (2.1–2.4) | 4.0 (3.8–4.3) | 3.7 (3.4–4.0) | 2.6 (2.4–2.7) |
| EIDD-2801 | 27.8 (21.1–47.6) | 55.1 | >50 | ~50 | ~50 |
| SN_5 | 2.4 (2.1–2.7) | 4.5 (4.2–4.9) | 5.0 (4.7–5.3) | 4.7 (4.3–5.1) | 4.3 (4.1–4.5) |
| SN_6 | 2.5 (2.3–2.8) | 5.9 (3.1–5.8) | 6.7 (5.6–8.1) | 5.3 (4.7–5.7) | 3.5 (3.1–3.9) |
| SN_9 | 4.5 (4.2–4.8) | 8.6 (8.0–9.3) | 15.0 (13.8–16.3) | 9.8 (8.7–10.1) | 8.1 (7.7–8.4) |
| SN_10 | 1.8 (1.6–2.0) | 3.7 (3.1–4.2) | 3.1 (2.7–3.5) | 3.7 (2.6–4.6) | 2.6 (2.3–2.9) |
| SN_11 | 1.3 (0.5–1.9) | 2.3 (2.1–2.5) | 4.3 (4.0–4.7) | 2.7 (2.4–2.8) | 2.6 (2.3–2.9) |
| SN_12 | 1.8 (1.6–2.0) | 4.7 (4.5–5.0) | 5.5 (5.1–6.0) | 5.2 (4.7–5.5) | 3.8 (3.5–4.1) |
| SN_13 | 3.8 (3.9–4.6) | 11.4 (9.3–14.3) | 14.8 (13.7–16.1) | 14.7 (12.5–17.7) | 11.1 (10.4–11.8) |
| SN_16 | 17.5 (15.4–20.2) | 15.6 (14.6–16.6) | 45.44 (42.6–[verify]) | 44.8 (41.6–48.7) | 32.3 (29.6–35.3) |
| SN_17 | 21.2 (20.1–22.5) | 27.2 (25.4–29.4) | 58.7 (54.8–63.3) | 44.9 (42.2–50.2) | 39.1 (36.8–41.5) |
| SN_22 | 1.3 (1.2–1.4) | 4.5 (4.1–5.1) | 4.8 (4.3–5.4) | 3.3 (3.0–3.7) | 2.7 (2.5–3.0) |
| SN_23 | 5.0 (4.7–5.3) | 18.6 (16.4–21.1) | 23.6 (22.1–25.6) | 17.4 (15.6–18.1) | 12.2 (11.0–13.5) |
| **Compound** | **A/Anhui/1/2013** | **A/Moscow/AS22/2026** | **A/PR/8/34** | **A/Victoria/2570/09** |  |
| NHC | 0.7 (0.6–0.8) | 1.3 (1.1–1.6) | 3.3 (3.0–3.6) | 1.5 (1.2–1.7) |  |
| EIDD-2801 | 21.5 (20.15–22.9) | 36.4 (33.7–39.1) | 40.3 (38.7–41.9) | 45.7 (42.2–46.2) |  |
| SN_5 | 2.3 (2.1–2.6) | 3.3 (3.2–3.3) | 7.9 (7.4–8.3) | 4.5 (3.4–5.7) |  |
| SN_6 | 2.5 (2.3–2.8) | 4.7 (4.5–4.8) | 4.2 (4.0–4.4) | 4.2 (3.6–4.8) |  |
| SN_9 | 5.9 (5.7–6.1) | 10.9 (9.7–12.4) | 8.9 (8.5–9.2) | 8.9 (8.4–9.4) |  |
| SN_10 | 2.1 (2.0–2.2) | 2.8 (2.6–3.0) | 4.0 (3.7–4.4) | 3.1 (2.8–3.5) |  |
| SN_11 | 1.8 (1.6–1.9) | 3.5 (3.3–3.7) | 1.8 (1.7–2.0) | 2.4 (2.2–2.7) |  |
| SN_12 | 1.9 (1.8–2.0) | 3.4 (3.2–3.5) | 3.7 (3.4–3.9) | 3.2 (2.9–3.6) |  |
| SN_13 | 5.1 (4.6–5.4) | 9.0 (8.2–9.8) | 11.5 (11.8–12.1) | 10.9 (10.4–11.4) |  |
| SN_16 | 13.1 (12.3–14.4) | 28.2 (23.9–58.8) | 33.0 (31.4–34.6) | 30.3 (28.1–32.6) |  |
| SN_17 | 21.2 (20.4–22.0) | 34.6 (32.2–36.7) | 50.7 (47.7–54.5) | 41.5 (38.9–44.0) |  |
| SN_22 | 1.7 (1.6–1.7) | 2.4 (2.2–2.5) | 3.6 (3.4–3.8) | 2.7 (2.4–2.9) |  |
| SN_23 | 8.3 (7.7–8.8) | 16.1 (15.1–17.2) | 15.3 (14.9–16.06) | 16.1 (15.4–16.9) |  |

**Figure 1.**
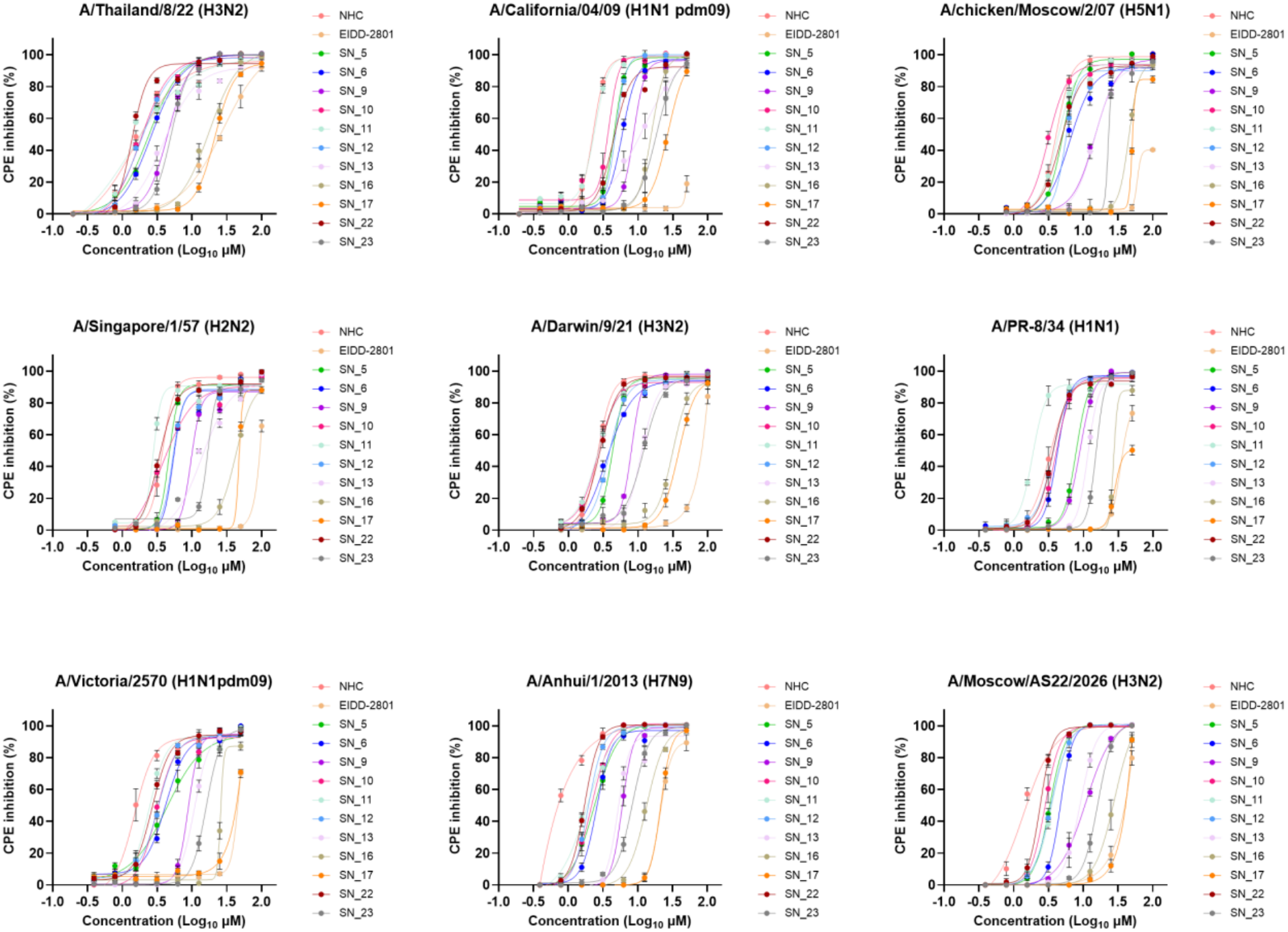
Concentration-response curves for inhibition of influenza A virus-induced CPE by NHC, EIDD-2801 and NHC ester conjugates in MDCK_Ln cells. Panels show the nine influenza A strains indicated above each graph. CPE inhibition was quantified by the MTT assay after 72 h.

Among the ester conjugates, SN_5, SN_6, SN_10, SN_11, SN_12 and SN_22 generally showed the strongest activity, with IC50 values predominantly in the low-micromolar range. SN_11 and SN_22 were particularly active against several strains: SN_11 showed IC50 values of 1.3 μM against A/Thailand/8/22, 2.3 μM against A/California/04/09, 1.8 μM against A/Anhui/1/2013 and 1.8 μM against A/PR/8/34; SN_22 showed values of 1.3, 4.5, 1.7 and 3.6 μM against the same strains, respectively.

SN_9 retained measurable activity against all nine influenza A strains, with IC50 values ranging from 4.5 to 15.0 μM. Its IC50 values were 4.5 μM against A/Thailand/8/22, 8.6 μM against A/California/04/09, 15.0 μM against A/chicken/Moscow/2/07, 9.8 μM against A/Singapore/1/57, 8.1 μM against A/Darwin/9/21, 5.9 μM against A/Anhui/1/2013, 10.9 μM against A/Moscow/AS22/2026, 8.9 μM against A/PR/8/34 and 8.9 μM against A/Victoria/2570/09.

SN_13 and SN_23 showed intermediate activity, while SN_16 and SN_17 were among the least active conjugates. The rank order was not the same for all viruses, indicating that the effect of ester modification depends on the chemical structure and may also depend on the context of the virus-cell interaction.

EIDD-2801 showed higher apparent IC50 values. IC50 values included 27.8 μM against A/Thailand/8/22, 55.1 μM against A/California/04/09, 21.5 μM against A/Anhui/1/2013, 36.4 μM against A/Moscow/AS22/2026 and 40.3 μM against A/PR/8/34.

### SN_9 protects mice against lethal influenza challenge

In the A/PR/8/34 (H1N1) model, vehicle-treated mice showed a progressive reduction in body weight, reaching the predefined humane endpoint threshold. Oseltamivir-treated mice maintained body weight more effectively and showed complete survival over the observation period. SN_9 administered at 300 mg/kg/day was associated with substantially improved body-weight recovery and survival compared with vehicle. EIDD-2801 at 500 mg/kg/day also improved the outcome relative to vehicle, although the survival curve remained below those of oseltamivir and SN_9 (Figure 2).

**Figure 2.**
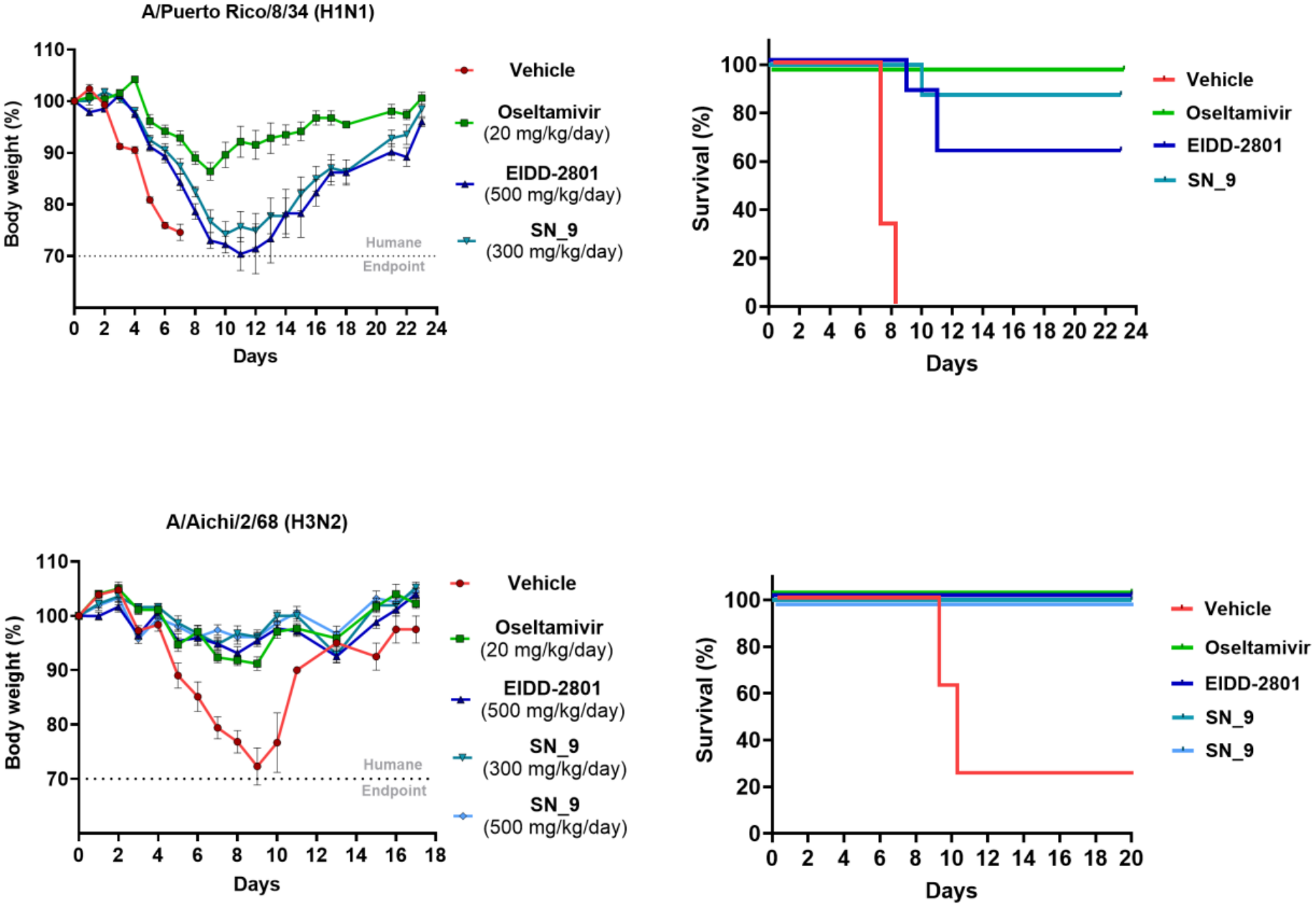
Protective efficacy of SN_9 in BALB/c mice following intranasal challenge with influenza A/PR/8/34 (H1N1) or A/Aichi/2/68 (H3N2). Body weight expressed as percentage of pre-infection body weight. Kaplan–Meier survival curves. Treatment was initiated 1 h before infection and administered twice daily for 5 days.

In the A/Aichi/2/68 (H3N2) model, vehicle-treated animals exhibited marked weight loss and reduced survival. In contrast, oseltamivir, EIDD-2801 and SN_9 at both 300 and 500 mg/kg/day were associated with preservation of body weight and survival throughout the observation period shown (Figure 2). The body-weight trajectories of SN_9-treated animals were comparable to those of the reference-treatment groups, with no evident loss of the protective effect at the lower SN_9 dose in the plotted experiment.

Each group contained eight mice. Doses: oseltamivir, 20 mg/kg/day; EIDD-2801, 500 mg/kg/day; SN_9, 300 mg/kg/day in the H1N1 model and 300 or 500 mg/kg/day in the H3N2 model.

## Discussion

The present study combines a broad in vitro comparison of NHC ester conjugates against nine influenza A strains with an in vivo evaluation of SN_9 in two mouse challenge models. NHC itself displayed broad low-micromolar activity across the tested panel, consistent with earlier work identifying NHC as a potent inhibitor of human, avian and swine influenza viruses [4]. SN_9, despite having intermediate potency in the MDCK_Ln assay, was associated with protection in both H1N1 and H3N2 mouse models. Together, these findings emphasize that the biological performance of nucleoside prodrugs is determined not only by the intrinsic activity of the nucleoside pharmacophore but also by the properties of the promoiety and its bioconversion.

NHC activity against influenza and the relevance of a mutagenic antiviral mechanism. The broad activity of NHC observed here is consistent with the seminal study by Yoon and colleagues, who demonstrated activity against influenza A and B viruses and RSV, incorporation of NHC into viral RNA, increased mutation frequency and efficacy in animal models [4]. The mechanism differs fundamentally from that of oseltamivir. Whereas oseltamivir blocks neuraminidase-dependent release of progeny virions, NHC triphosphate acts as a nucleotide substrate for RdRp and increases the fraction of viral genomes carrying transition mutations. This mechanism may provide a distinct resistance profile and a basis for combination strategies with agents targeting other stages of the replication cycle.

Recent work has further strengthened the rationale for NHC-based influenza treatment. A 2025 study reported that NHC synergized with inhibitors of pyrimidine biosynthesis, including inhibitors of dihydroorotate dehydrogenase and CTP synthetase, across several influenza A subtypes. The proposed basis is complementary restriction of nucleotide availability and increased mutagenic pressure on viral RNA synthesis [14]. In parallel, studies published in 2025 reported in vivo activity of molnupiravir in influenza models, including reduced viral burden and lung injury, and examined its combination with oseltamivir [15,16]. These findings place the current work within a rapidly developing area of influenza antiviral research rather than treating NHC solely as a COVID-19 drug.

The activity profile demonstrates that adding a hydrophobic aromatic group improve antiviral potency. SN_5, SN_6, SN_10, SN_11, SN_12 and SN_22 generally showed low-micromolar IC50 values, whereas SN_16 and SN_17 were less active across many of the same strains. This non-uniform pattern is consistent with the broader SAR reported for NHC ester prodrugs. SN_22 again showed comparatively strong activity, including low-micromolar IC50 values against all nine influenza A strains.

SN_9 is chemically distinct in that its 5′-O-substituent is a 3-phenylpropionyl group, in which the phenyl ring is separated from the ester carbonyl by a two-carbon chain. The phenyl group increases hydrophobic surface area, while the flexible aliphatic spacer may provide a different steric and conformational environment around the ester bond than directly attached aromatic carboxylates. This architecture could influence membrane association and the accessibility of the ester to hydrolytic enzymes.

EIDD-2801 showed markedly higher apparent IC50 values than NHC and the most active conjugates. This observation should be interpreted in the context of the prodrug activation pathway. Molnupiravir is designed to undergo hydrolysis to NHC, and the efficiency of that process can vary with cell type and experimental conditions. An assay that exposes cells to intact EIDD-2801 may therefore measure the capacity of the particular cell system to activate the prodrug as well as the downstream antiviral activity of NHC. The lower apparent potency of EIDD-2801 in MDCK_Ln cells should not be equated with lack of in vivo efficacy.

Indeed, NHC itself has demonstrated strong anti-influenza activity, and published mouse studies have reported protective effects of EIDD-2801/molnupiravir, including reductions in viral load and disease-associated lung injury [4,15,16].

SN_9 was associated with improved body weight and survival after challenge with both A/PR/8/34 (H1N1) and A/Aichi/2/68 (H3N2). The reproducibility of the protective direction across two influenza A subtypes is encouraging and complements the broad in vitro activity observed across nine strains. In the H3N2 model, both SN_9 dose groups showed survival throughout the observation period, while in the H1N1 model SN_9 improved survival compared with vehicle. These results provide an in vivo proof of concept for SN_9 as an anti-influenza candidate.

## Conclusions

NHC and multiple NHC ester conjugates demonstrated in vitro activity against a diverse panel of nine influenza A virus strains. Several conjugates, including SN_5, SN_6, SN_10, SN_11, SN_12 and SN_22, showed low-micromolar potency, while SN_9 retained activity across all tested strains. In two BALB/c mouse challenge models, SN_9 treatment initiated one hour before infection and continued twice daily for five days was associated with improved body-weight outcomes and survival compared with vehicle. The results support further investigation of NHC ester conjugates as anti-influenza candidates and identify SN_9 as a compound warranting detailed pharmacokinetic, virological and post-exposure efficacy studies.

## Author Contributions

Conceptualization, A.E.S. and V.A.G.; methodology, A.E.S., N.S.S. and E.S.D.; investigation, A.E.S., S.I.L. and A.M.I.; formal analysis, A.E.S. and S.I.L.; resources, N.A.Z. and V.A.G.; writing-original draft preparation, A.E.S.; writing-review and editing, A.E.S., N.S.S. and V.A.G.; supervision, V.A.G.

## Institutional Review Board Statement

This study was approved by the Biomedical Ethics Committee of the Gamaleya Center (protocol #48 dated June 16, 2023).

## Data Availability Statement

The data supporting the findings of this study are available from the corresponding author upon reasonable request.

## References

[1] World Health Organization. Global Influenza Programme. Influenza (seasonal): fact sheet and surveillance resources. WHO; current version to be cited at submission.

[2] Petrova VN, Russell CA. The evolution of seasonal influenza viruses. Nat Rev Microbiol. 2018;16:47–60. doi:10.1038/nrmicro.2017.118.

[3] Uyeki TM, Bernstein HH, Bradley JS, et al. Clinical practice guidelines by the Infectious Diseases Society of America: 2018 update on diagnosis, treatment, chemoprophylaxis, and institutional outbreak management of seasonal influenza. Clin Infect Dis. 2019;68(6):e1–e47. doi:10.1093/cid/ciy866.

[4] Yoon JJ, Toots M, Lee S, et al. Orally efficacious broad-spectrum ribonucleoside analog inhibitor of influenza and respiratory syncytial viruses. Antimicrob Agents Chemother. 2018;62(8):e00766–18. doi:10.1128/AAC.00766-18.

[5] Darnotuk ES, Siniavin AE, Shastina NS, et al. Synthesis and antiviral activity of novel β-D-N4-hydroxycytidine ester prodrugs as potential compounds for the treatment of SARS-CoV-2 and other human coronaviruses. Pharmaceuticals. 2024;17(1):35. doi:10.3390/ph17010035.

[6] Siniavin AE, Gushchin VA, Shastina NS, et al. New conjugates based on N4-hydroxycytidine with more potent antiviral efficacy in vitro than EIDD-2801 against SARS-CoV-2 and other human coronaviruses. Antiviral Res. 2024;225:105871. doi:10.1016/j.antiviral.2024.105871.

[7] An YJ, Choi SM, Choi ER, et al. Synthesis and biological evaluation of new β-D-N4-hydroxycytidine analogs against SARS-CoV-2, influenza viruses and DENV-2. Bioorg Med Chem Lett. 2023;83:129174. doi:10.1016/j.bmcl.2023.129174.

[8] Russian Federation Patent RU 2791806 C1. Use of 5′-O-(3-phenylpropionyl)-N4-hydroxycytidine to inhibit influenza virus replication in vitro and in vivo. Published 13 March 2023.

[9] World Health Organization. Manual for the laboratory diagnosis and virological surveillance of influenza. WHO; 2011.

[10] Reed LJ, Muench H. A simple method of estimating fifty per cent endpoints. Am J Hyg. 1938;27(3):493–497.

[11] Mosmann T. Rapid colorimetric assay for cellular growth and survival: application to proliferation and cytotoxicity assays. J Immunol Methods. 1983;65(1–2):55–63. doi:10.1016/0022-1759(83)90303-4.

[12] Watanabe W, Konno K, Ijichi K, Inoue H, Yokota T, Shigeta S. MTT colorimetric assay system for the screening of antiorthomyxo- and anti-paramyxoviral agents. J Virol Methods. 1994;48(2–3):257–265. doi:10.1016/0166-0934(94)90124-4.

[13] Percie du Sert N, Hurst V, Ahluwalia A, et al. The ARRIVE guidelines 2.0: updated guidelines for reporting animal research. PLoS Biol. 2020;18(7):e3000410. doi:10.1371/journal.pbio.3000410.

[14] Schrell L, Scheibner D, Dickmanns A, et al. Inhibitors of pyrimidine synthesis synergize with N4-hydroxycytidine to diminish influenza virus replication. Antiviral Res. 2025;244:106286. doi:10.1016/j.antiviral.2025.106286.

[15] Feng X, Yang X, Hu X, et al. The combinatorial activities of oseltamivir and molnupiravir against influenza virus infections in vitro and in vivo. Virology. 2025;611:110642. doi:10.1016/j.virol.2025.110642.

[16] Qian B, Luo R, Shen B, et al. EIDD-2801 resists to infection and co-infection of SARS-CoV-2 and influenza virus. Virol J. 2025;22:126. doi:10.1186/s12985-025-02755-1.

